# Self-supervised restoration of three-dimensional fluorescence images under coupled degradations

**DOI:** 10.64898/2026.11.27.769661

**Authors:** Haomiao Yang, Gang Huang, Mingsi Tong, Huijun Gao

## Abstract

Three-dimensional (3D) fluorescence imaging is essential for visualizing and quantifying the multiscale organization of biological systems from tissue architecture to subcellular structures. However, current fluorescence imaging of 3D multiscale biological structures remains challenging due to the coupled effects of spatially varying resolution anisotropy, optical aberrations, diffraction blur and measurement noise. Many existing image-restoration methods rely on predefined point spread functions (PSFs) or supervised training data and do not explicitly model the spatially varying optical image-formation process, thereby limiting their ability to disentangle these coupled degradations. Here, we present SSED (self-supervised spatial-enhanced deconvolution), a physics-guided computational imaging framework that jointly restores specimen structure and estimates the sample-specific optical response directly from a single raw stack. Rather than requiring external training data or prior optical calibration, SSED embeds a learnable optical forward model within a generative optimization loop to improve the overall 3D image quality, enabling adaptive, calibration-free 3D image restoration across diverse specimens, imaging regimes and microscopy platforms. In particular, SSED improved axial resolution by 122.17% and reduced 3D resolution anisotropy by 44.02% relative to representative methods. Building on this substantial capacity for 3D structural restoration, SSED matched or exceeded the 3D morphological fidelity and apparent axial isotropy of hardware-enhanced microscopy under certain imaging conditions, including triple-view confocal and four-beam interference structured illumination microscopy (4B-SIM). In volumetric mouse brain morphometry, SSED suppresses statistical bias arising from optical-system anisotropy, reducing the anisotropy of segmented cell nuclei by 29.4% and improves the cross-view consistency of dendritic-spine segmentation, with a 181.0% increase in the spine-ROI Dice score. By improving measurement isotropy across cellular and subcellular scales, SSED provides a foundation for high-fidelity quantitative morphometry of large, structurally complex biological systems

## Introduction

Resolving the three-dimensional (3D) architecture of living systems—from organelle contacts to whole-brain synaptic wiring—requires translating fluorescence photon distributions into faithful geometric measurements^1–4^. However, every 3D volume is captured through a distorting optical medium created by the specimen itself. As photons traverse heterogeneous tissue, sample-induced wavefront aberrations, optical-system anisotropy, diffraction blur, and mixed Poisson–Gaussian sensor noise coalesce into a tightly coupled 3D degradation field^5–12^.

Crucially, this compound distortion does not merely degrade visual sharpness; it systematically corrupts quantitative morphometry. Inter-plane fluorescence crosstalk obscures true structural boundaries between densely packed structures, axial point spread function (PSF) asymmetry elongates and contorts solid fluorescent bodies along the optical axis, and spatially varying aberrations delocalize delicate filamentous or punctate features, distorting their intrinsic 3D connectivity and orientation. Without disentangling these coupled physical processes within the specimen’s native volumetric domain, downstream morphometry remains fundamentally biased.

Prevailing computational restoration strategies cannot fully break this physical entanglement because they represent the specimen’s 3D structure as independent two-dimensional (2D) optical sections or rely on predefined physical priors. Such a 2D representation neglects the inherently 3D propagation of fluorescence photons throughout the specimen, thereby compromising the continuity of 3D biological structures. Similarly, chaining specialized modules—such as sequential denoising, super-resolution, and axial interpolation—creates an error-propagating cascade in which artifacts introduced upstream can fall outside the statistical assumptions of downstream algorithms, causing errors to accumulate rather than be corrected. Moreover, deep-learning models are typically trained on task- and dataset-specific distributions^13–17^, whereas conventional deconvolution algorithms commonly assume fixed or externally specified PSFs^18–21^. These assumptions limit their ability to account for sample-dependent, spatially varying refraction and scattering during light propagation through heterogeneous biological specimens.

Here we report SSED (self-supervised spatial-enhanced deconvolution), a physics-guided restoration framework that jointly restores specimen structure and estimates the sample-specific 3D optical response underlying the coupled image-degradation process. Conventional supervised learning focuses on learning mappings from degraded inputs to high-quality reference images using external training data^5,16,17,22,23^. By contrast, SSED introduces a fundamentally different restoration paradigm: instead of training a neural network to memorize a limited set of clean targets from external examples, it deduces how the corrupted observation was physically formed. Formulated within a physics-guided generative optimization architecture, it synthesizes a 3D estimate of the specimen’s fluorescence distribution that is convolved with a learnable 3D PSF and superimposed on a learnable non-uniform background to reproduce the raw acquisition. Consequently, as the forward physics of optical convolution and background formation holds universally across fluorescence microscopes, learning to explain the degradation directly on the test volume frees restoration from external training priors, parameter calibrations, and hardware sensors.

To our knowledge, SSED is the first method to adaptively reconstruct fluorescence volumes under spatially heterogeneous degradation without relying on a predefined system parameter. Built on a self-supervised learning framework, SSED enables adaptive, calibration-free 3D image restoration from a single conventionally acquired stack across diverse living and fixed specimens. We evaluated the performance of SSED across multiple microscopy modalities, including two-photon, light-sheet, confocal and structured illumination microscopy (SIM), as well as chemical-section fluorescence micro-optical sectioning tomography (CS-fMOST). SSED improves overall volumetric image quality through enhanced spatial resolution, resolution isotropy and noise suppression. In particular, SSED improved axial resolution by an average of 122.17% relative to the raw volumes. Compared with representative methods for lateral resolution enhancement, SSED reduced the 3D resolution anisotropy by an average of 44.02% across these microscopy modalities. Under certain imaging conditions, this capacity for 3D structural restoration enabled SSED to achieve morphological fidelity and apparent axial isotropy comparable to those of hardware-intensive platforms, including triple-view line-scanning confocal microscopy (TripleView)^24^ and 4B-SIM^25^.

In volumetric mouse brain morphometry, SSED mitigates statistical bias introduced by optical-system anisotropy, reducing anisotropy in segmented cell nuclei by 29.4% and systematic z-axis orientation bias in dendritic spines by 64.6%. In the dendritic-spine segmentation experiments, SSED improves segmentation consistency across orthogonal spatial planes, reducing view-dependent differences and increasing the dendrite Dice score and spine-ROI Dice score by 32.7% and 181.0%, respectively. This cross-view self-consistency assessment provides a more reliable basis for segmentation-based 3D morphometry. SSED extends the quantitative reach of standard fluorescence microscopy by grounding 3D image restoration in physical principles. This provides a more reliable measurement basis for characterizing biological organization and testing hypotheses across scales.

## Results

### Physics-guided blind deconvolution within a 3D deep image prior

In volumetric fluorescence imaging, fluorophore emissions traversing inhomogeneous tissue experience wavefront aberrations, anisotropic axial blurring arising from the optical system, and mixed Poisson–Gaussian photon-detection noise (Fig. 1a). Consequently, a recorded 3D image stack *g* ∈ ℝ*^D^*^×*H*×W^ represents the coupled product of the underlying specimen structure *x* convolved with an unknown, specimen-dependent 3D PSF and corrupted by background fluorescence and sensor noise.

**Fig. 1.**
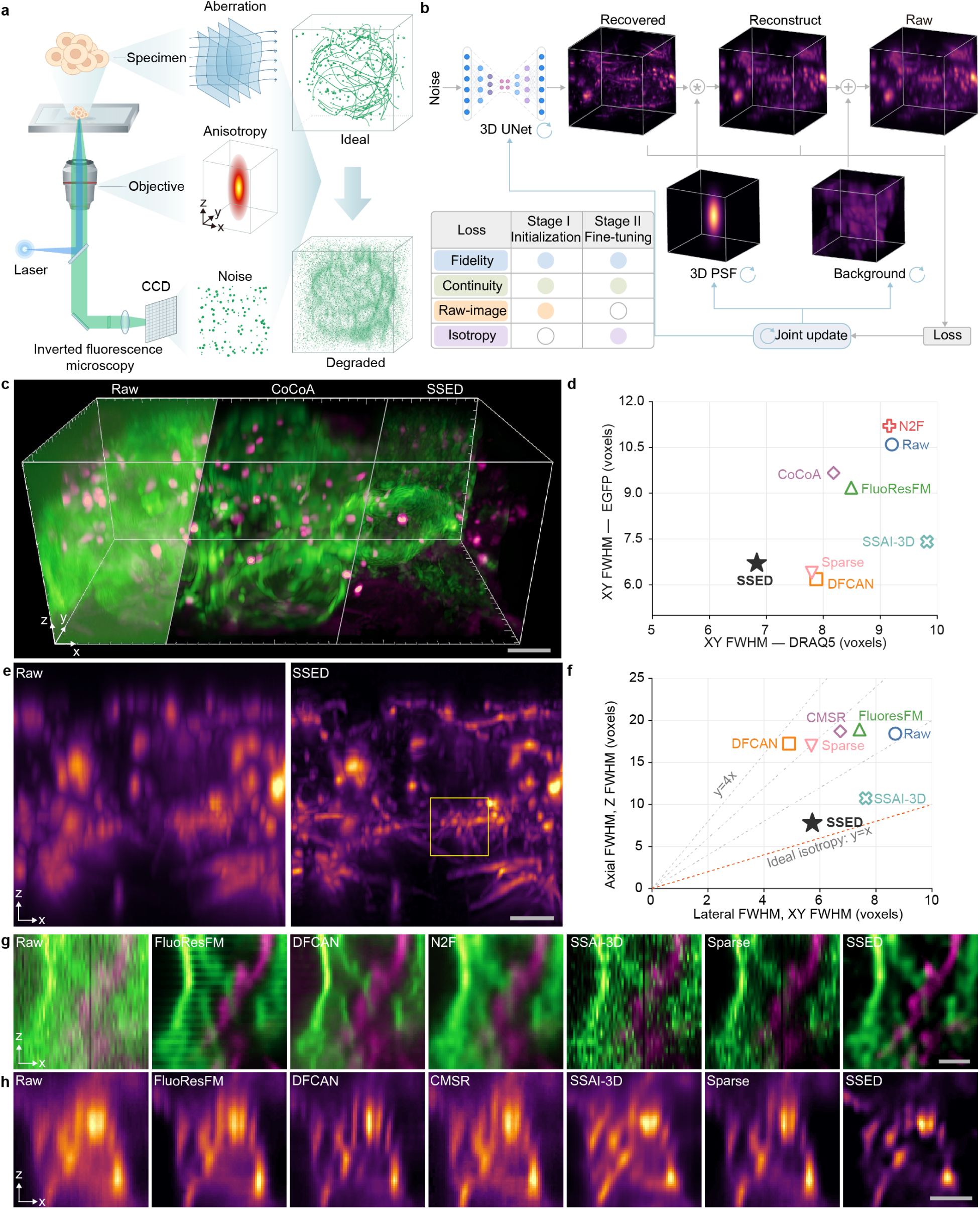
SSED jointly models coupled 3D fluorescence degradation and improves volumetric resolution. **a**, Schematic of coupled degradation in 3D fluorescence imaging, including sample-induced wavefront aberration, anisotropic axial blurring, and Poisson–Gaussian detection noise. **b**, SSED workflow: a fixed 3D noise tensor is mapped by a 3D encoder–decoder network to a candidate volume, which is convolved with a learnable spatial PSF and combined with a learnable background to reproduce the measured observation. Fidelity and continuity losses are applied throughout optimization, whereas structural-initialization and axial-isotropy losses are used in stages I and II, respectively. **c**, Representative volume rendering of DRAQ5-labeled nuclear DNA (magenta) and EGFP-labeled endoplasmic reticulum (green) in human induced pluripotent stem cells, shown for Raw, CoCoA and SSED. **d**, Channel-specific lateral resolution quantified by the FWHM in the DRAQ5 and EGFP channels. Lateral FWHM was calculated as the mean of the FWHM values along the x and y axes; each method was summarized from 100 quality-controlled local Gaussian fits. **e**, xz MIPs of B16F10 mouse melanoma cells, in which actin was labeled with Alexa Fluor 488–phalloidin, before and after SSED restoration. **f**, Axial-versus-lateral resolution analysis of the sample shown in **e**, plotted as axial FWHM against lateral FWHM; each method was summarized from 100 quality-controlled local fits. Dashed lines indicate y = x, y = 2x, y = 3x and y = 4x, corresponding to axial-to-lateral FWHM ratios of 1, 2, 3 and 4, respectively. **g,h**, Enlarged axial sections corresponding to the samples shown in **c** and **e**, respectively, comparing the indicated restoration methods. Scale bars, 5 μm (**c** and **e**), 1 μm (**g**), 2 μm (**h**).

Recovering a sharp 3D representation from a single degraded fluorescence volume is an ill-posed blind-deconvolution problem. Voxel-space methods address this ambiguity with hand-crafted regularizers^18,20,26^. Their assumptions may fail when the specimen morphology differs from the imposed prior, while inappropriate regularization weights can produce residual blur or reconstruction artifacts^27,28^. Deep Image Prior (DIP) takes a different approach by representing the unknown image as the output of a neural network driven by fixed random noise^29^. This reparameterizes the reconstruction from voxel values to network weights and introduces the network architecture as an implicit bias toward spatially continuous image structures.

Building on this parameterization, we extend DIP to native 3D space through an end-to-end physics-guided generative model that jointly estimates specimen structure and sample-specific image formation from a single observation (Fig. 1b). SSED comprises three coupled components, a generative structure module, a specimen-adaptive image-formation module and a two-stage curriculum optimizer. The generative structure module maps a fixed 3D random-noise tensor *z* to an estimate of the specimen fluorescence distribution,

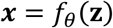

The specimen-adaptive image-formation module then predicts the measured volume by convolving *x* with a learnable 3D PSF ℎ*_α_* and adding a learnable background field *b_β_*,

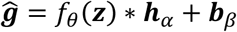

To represent higher-order wavefront distortions caused by intracellular and tissue-level refractive-index heterogeneity while maintaining a stable optimization landscape, we decompose the PSF into a system-level base component and a specimen-specific residual,

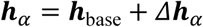

Here, ℎ_base_ is a parametric 3D Gaussian kernel that approximates the dominant diffraction response of the microscope, whereas *Δ*ℎ*_α_* is a learnable voxel-space residual tensor that captures asymmetric and higher-order deviations from ideal diffraction. For large volumes with spatially heterogeneous degradation, the same image-formation module estimates local effective PSFs by optimizing over 3D sub-volumes.

Although the DIP parameterization reduces reliance on hand-crafted voxel-level regularizers, SSED still requires coordinated optimization of the specimen representation and the learnable image-formation model. During early optimization, these components can compensate for one another, making the initial structural estimate unstable. We therefore use a two-stage curriculum optimizer with four complementary constraints (Fig. 1b). The data-fidelity loss *L*_fid_ enforces consistency between the predicted volume *ĝ* and the measured volume *g* , while the 3D continuity loss *L*_cont_ promotes continuous morphological transitions across all three dimensions. These two constraints remain active throughout both stages.

Stage 1, termed structural initialization, introduces an auxiliary loss *L*_init_ that anchors *x* to the coarse low-frequency intensity distribution of *g*. This accelerates convergence and limits collapse toward the unit-impulse PSF solution. In Stage 2, termed adaptive axial-isotropy refinement, *L*_init_ is replaced by an adaptive axial-isotropy loss *L*_iso_. It constrains the spatial anisotropy of the reconstructed fluorescence distribution by limiting excessive axial extent around local 3D centroids. Its weight is adapted to the degree of axial stretching estimated from the input volume.

Together, these components formulate single-volume restoration as the joint inference of specimen structure and sample-specific image formation under data-fidelity, 3D continuity, initialization and axial-isotropy constraints.

### Comprehensive spatial-resolution enhancement resolves 3D cellular architecture

We benchmarked SSED on a public spinning-disk confocal dataset of human induced pluripotent stem cells (hiPSCs) stained with DRAQ5-labeled nuclear DNA and EGFP-labeled endoplasmic reticulum, comparing performance against some representative methods: four 2D slice-based algorithms—Noise2Fast^30^ (denoising), FluoResFM^15^ (foundation-model deconvolution), DFCAN^16^ (super-resolution) and SSAI-3D^12^ (anisotropy correction). Two restoration algorithms that support 3D processing, Sparse^18^ (regularized deconvolution) and CoCoA^19^ (self-supervised aberration correction) were also included. Additionally, we evaluated a cascaded pipeline combining DFCAN lateral super-resolution with SSAI-3D axial correction (DF–SSAI). The cascade introduced pronounced banding artifacts (Supplementary Fig. 1), consistent with error accumulation when sequential corrections neglect the spatial coupling inherent in 3D image formation.

Compared with Raw and CoCoA, SSED suppressed noise and background while revealing fine punctate and reticular structures in the 3D volume renderings (Fig. 1c). To quantify lateral feature widths, we measured the full width at half maximum (FWHM) in both channels. SSED yielded FWHM values similar to those of DFCAN and Sparse, two methods specifically designed to enhance lateral resolution with all three methods achieving lower lateral FWHM values than the other restoration methods (Fig. 1d).

The orthogonal xz views further distinguished the methods in noise suppression and preservation of axial structure (Fig. 1g). Although DFCAN enhanced lateral features, pronounced axial elongation remained visible in the restored volumes. Residual noise obscured fine structures in the SSAI-3D and Sparse results, whereas Noise2Fast suppressed noise without visibly sharpening biological features. FluoResFM produced staircase-like artifacts in the endoplasmic-reticulum channel, with discontinuities along the axial direction.

We next examined SSED in a distinct cellular and imaging context using an independent, publicly available 3D dataset of B16F10 mouse melanoma cells. In this dataset, actin was labeled with Alexa Fluor 488–phalloidin and imaged by line-scanning confocal microscopy. Image degradation was particularly apparent in the axial views of the raw volume (Fig. 1e). We compared SSED with DFCAN, Noise2Fast, SSAI-3D, FluoResFM, Sparse and CMSR, a deep-learning-based framework for cross-modality super-resolution^17^.

In B16F10 cells, SSED yielded lateral FWHM values similar to those of DFCAN and Sparse, both optimized primarily for lateral resolution enhancement (Fig. 1f). Axial FWHM measurements further distinguished the methods. SSED reduced the median axial FWHM from 18.42 voxels in Raw to 7.83 voxels, corresponding to a 57.5% reduction. Relative to Raw, SSAI-3D reduced median axial FWHM by 41.7%, whereas DFCAN and Sparse achieved reductions of 6–8%. Together, these results indicate that SSED achieved more balanced enhancement of volumetric resolution, with particularly pronounced gains in the axial direction (Fig. 1f,h).

We next assessed resolution anisotropy using the ratio of median axial FWHM to median lateral FWHM. This ratio decreased from 2.12 in Raw to 1.37 with SSED, approaching the isotropic reference value of 1. SSAI-3D yielded a similar ratio of 1.41, although its larger FWHM values indicated lower spatial resolution than SSED. By comparison, DFCAN and FluoResFM yielded ratios of 3.52 and 2.55, respectively, both exceeding the Raw value. These elevated ratios indicated that 2D slice-based methods could not overcome the spatial constraints of slice-wise processing to redistribute fluorescence signal across the volume and achieve consistent gains in the resolution of biological structures along the axial and lateral dimensions.

To determine whether the gains in spatial resolution were accompanied by enhanced image contrast, we quantified relative intensity variation using the coefficient of variation (CV). CV was calculated within 50 spatially matched 3D windows shared across Raw and all restoration methods. The median CV increased from 0.309 in Raw to 0.711 with SSED, the highest value among the restoration methods (Supplementary Fig. 1). This more than twofold increase was consistent with the contrast enhancement achieved by SSED background suppression and aberration correction.

### SSED systematically corrects multiple coupled degradations

Controlled sphere phantoms provided a direct test of SSED under progressively broader axial PSFs. We generated synthetic volumes by convolving the sphere phantoms with 3D Gaussian PSFs with systematically increasing axial standard deviation *σ_z_* (Fig. 2a and Methods). The imposed PSFs spread fluorescence over an increasingly broad range along z, causing the sphere signals to appear axially elongated. Guided by the axial-isotropy loss, SSED compensated for this PSF-induced axial redistribution of fluorescence, yielding more compact axial fluorescence profiles and bringing the axial-to-lateral FWHM ratio closer to 1 (Fig. 2b). At the largest tested *σ_z_*, the default axial support of the modeled PSF was insufficient to capture the broad PSF tail, so the reconstructed spheres remained axially broader than laterally. Extending the PSF support along z to encompass this tail brought the FWHM ratio close to 1 (Supplementary Fig. 2).

**Fig. 2.**
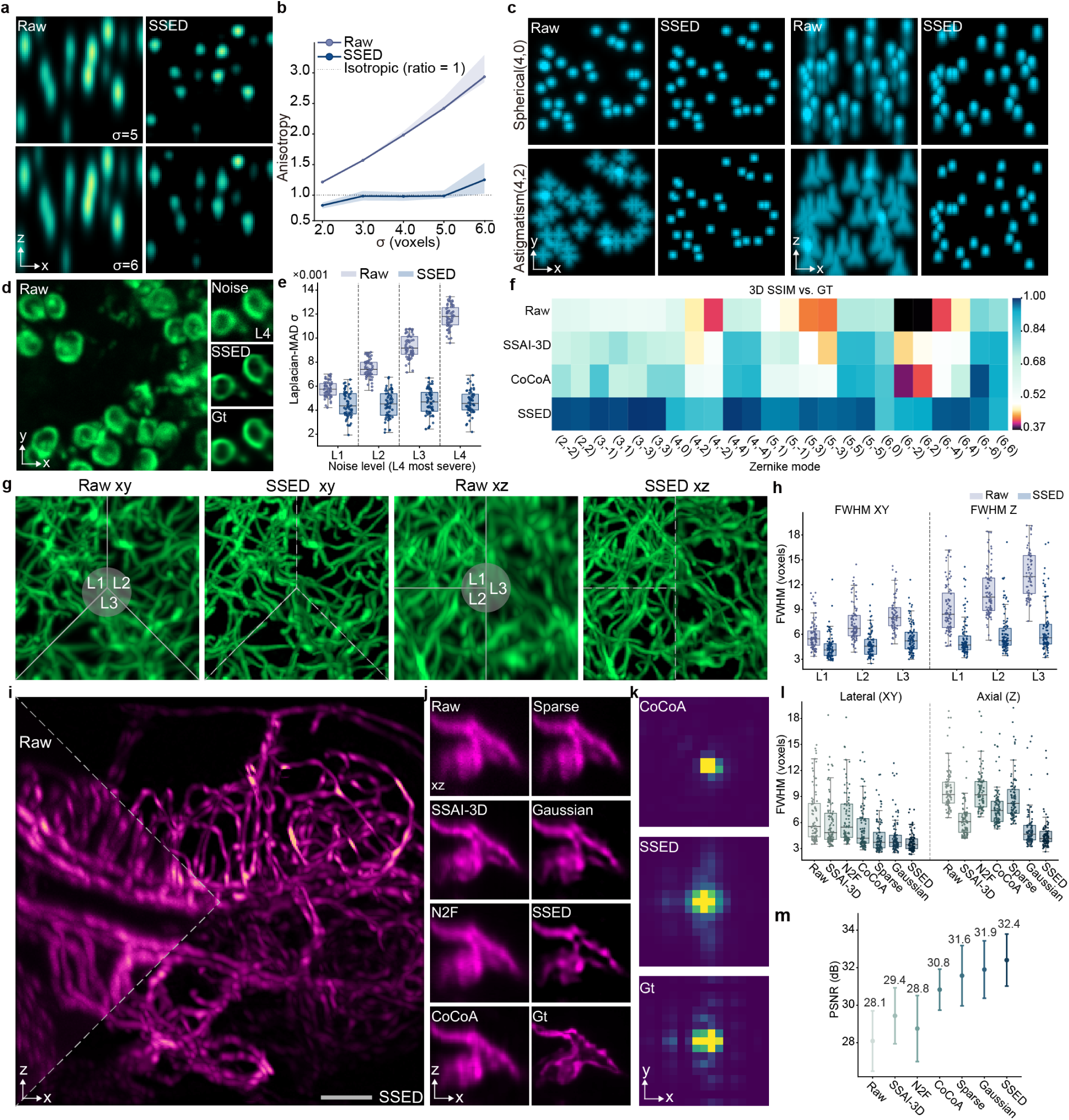
SSED recovers individual and combined degradations in synthetic volumes with known references. a,b, Isotropic-sphere volumes degraded with Gaussian PSF (σ_xy_= 1 voxel; σ_z_ = 5 or 6 voxels) before and after restoration (**a**), and axial-to-lateral FWHM ratios across σ_z_ = 2– 6 voxels (**b**); lines show medians, shading shows the interquartile range and the dashed line marks an isotropic ratio of 1. The simulation contained 300 synthetic spheres. **c**, xy and xz projections of spheres degraded by primary spherical aberration or secondary astigmatism at 0.3 λ RMS wavefront error. **d**, Synthetic cell volumes at Poisson–Gaussian noise level L4 (the most severe of the four levels) and local Raw, SSED and ground-truth views. **e**, Distribution of slice-wise Laplacian–MAD estimates across four noise levels (*n* = 60 axial slices per volume). **f**, 3D SSIM across 24 Zernike modes at 0.3 λ RMS. **g,h**, Microtubule networks degraded with Gaussian PSFs of (σ_xy_, σ_z_) = (1,2), (1.5,3) and (2,4) voxels (**g**), and corresponding lateral and axial FWHM measurements (*n* = 100 local intensity peaks per method) (**h**). **i**, Coupled-degradation zebrafish vascular volume and SSED restoration. **j**, Local xz comparisons of Raw, Sparse, SSAI-3D, Noise2Fast, CoCoA, the Gaussian-only PSF ablation and SSED against ground truth. **k**, Estimated and ground-truth 3D PSFs. **l**, FWHM across 10 matched 80 × 80 × 80-voxel blocks (n = 10 blocks per condition). **m**, PSNR for the same blocks; bars, mean ± s.d.. In **e**,**h** and **l**, boxes show the median and interquartile range, with whiskers extending to the most distant value within 1.5 × IQR. Scale bar, 30 μm (**i**).

We next evaluated restoration under optical aberrations using 3D PSFs generated by applying 24 Zernike modes individually. Wavefront root-mean-square (RMS) distortions spanned 0.1–0.4 *λ* (Fig. 2c,f and Supplementary Fig. 3). At 0.3 *λ* RMS, primary spherical aberration and secondary astigmatism each produced pronounced flare and axial distortion in the raw bead images. SSAI-3D and CoCoA did not fully remove these distortions, whereas SSED recovered compact, symmetric bead morphology (Fig. 2c and Supplementary Fig. 3). To quantify restoration accuracy, we compared the restored volumes with the ground truth using the volumetric structural similarity index (SSIM). At 0.3 *λ*, mean SSIM across the 24 modes increased from 57.95% in Raw to 95.09% with SSED, compared with 68.88% for SSAI-3D and 71.56% for CoCoA (Fig. 2f). These results indicate that the learnable PSF of SSED enables robust correction across diverse optical aberration modes.

Photon-limited conditions challenge restoration by combining photon shot noise with detector readout noise, both of which perturb the recorded fluorescence. We therefore generated noisy observations from blurred synthetic cell volumes using a mixed Poisson–Gaussian noise model:

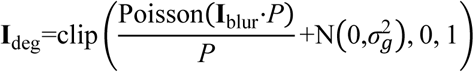

where *P* denotes the peak photon count and *σ_g_* denotes the normalized standard deviation of Gaussian readout noise. Across four noise levels (L1–L4, with L4 the most severe), SSED suppressed noise while preserving the continuity of intracellular boundaries (Fig. 2d). To quantify residual noise, we computed slice-wise Laplacian–median absolute deviation (Laplacian–MAD) estimates. SSED yielded the lowest median estimate across these slices at all four noise levels (Fig. 2e).

We then tested filament separation using synthetic microtubule networks blurred with progressively broader 3D Gaussian PSFs ((*σ_xy_*, *σ_z_*) = (1, 2), (1.5, 3) and (2,4) for L1–L3, in voxels; Fig. 2g,h). SSED separated closely apposed filaments that were merged in the blurred raw volumes (Fig. 2g). Under the most severe blur condition (L3), we measured the lateral and axial FWHM of local intensity peaks. Relative to Raw under the same condition, SSED reduced median lateral and axial FWHM by 35.03% and 56.88%, respectively (Fig. 2h).

Having tested axial blur, optical aberrations and noise separately, we examined the performance of SSED when all three were present in the same volume. As a reference, we used a 3D volume of zebrafish vascular endothelium corrected for optical aberrations and resolution anisotropy. The volume was acquired from a Tg(kdrl:EGFP) zebrafish, in which the kdrl/flk1 promoter drives endothelial EGFP expression^31^. We convolved the reference with a spatially anisotropic 3D confocal PSF incorporating a random combination of Zernike aberrations (0.15 *λ* RMS). We then added mixed Poisson–Gaussian noise (Fig. 2i and Methods).

In the xz sections, SSAI-3D reduced axial elongation but left sidelobe artifacts, whereas Noise2Fast suppressed noise while leaving structural blur. Sparse sharpened lateral features, but axial elongation and sidelobe artifacts remained (Fig. 2j). Relative to the degraded input (Raw), SSED reduced median lateral and axial FWHM by 38% and 55%, respectively (Fig. 2l). The ratio of median axial FWHM to median lateral FWHM decreased from 1.67 to 1.21, indicating that feature widths became more similar across the two directions. SSED also yielded the highest mean peak signal-to-noise ratio (PSNR) across 10 volumetric blocks, using the corrected volume as the reference (Fig. 2m and Methods).

The PSF estimated by SSED more closely resembled the PSF used to generate the degraded input than did the estimate from CoCoA (Fig. 2k and Supplementary Fig. 4). The Gaussian-only ablation retained the 3D Gaussian base kernel and omitted the learnable aberration residual Δ**h***_α_*. This ablation left more sidelobe artifacts than full SSED (Fig. 2j), supporting a contribution of the residual term to suppressing aberration-related artifacts under the combined degradations tested.

### Restoration quality matching hardware-enhanced approaches

Having evaluated SSED under controlled degradations, we asked how closely it could reproduce fine structures resolved by hardware-enhanced microscopy. Multi-objective fusion^24^ and multi-beam interferometry^25^ can improve volumetric resolution, and adaptive optics (AO) can correct specimen-induced wavefront aberrations. These strategies require specialized optical components and may involve additional alignment or calibration.

We applied SSED and five baseline methods to the same raw single-view 3D stacks of mitochondria in HCT-116 human colon carcinoma cells. The hardware reference was obtained with TripleView line-scanning confocal microscopy^24^, which combines views acquired through three orthogonal objectives by multiview registration and deconvolution to improve resolution isotropy (Fig. 3a–c and Supplementary Fig. 5). We focused the visual comparison on Sparse for its balance of structural fidelity and resolution enhancement, and on SSAI-3D as the only baseline specifically designed for axial deblurring. Horizontal stripes were visible in the axial MIPs of the SSAI-3D reconstruction. Sparse sharpened lateral features, but the mitochondria remained elongated along z. From the same single-view input, SSED suppressed noise and reduced the apparent axial elongation of mitochondrial structures (Fig. 3c).

**Fig. 3.**
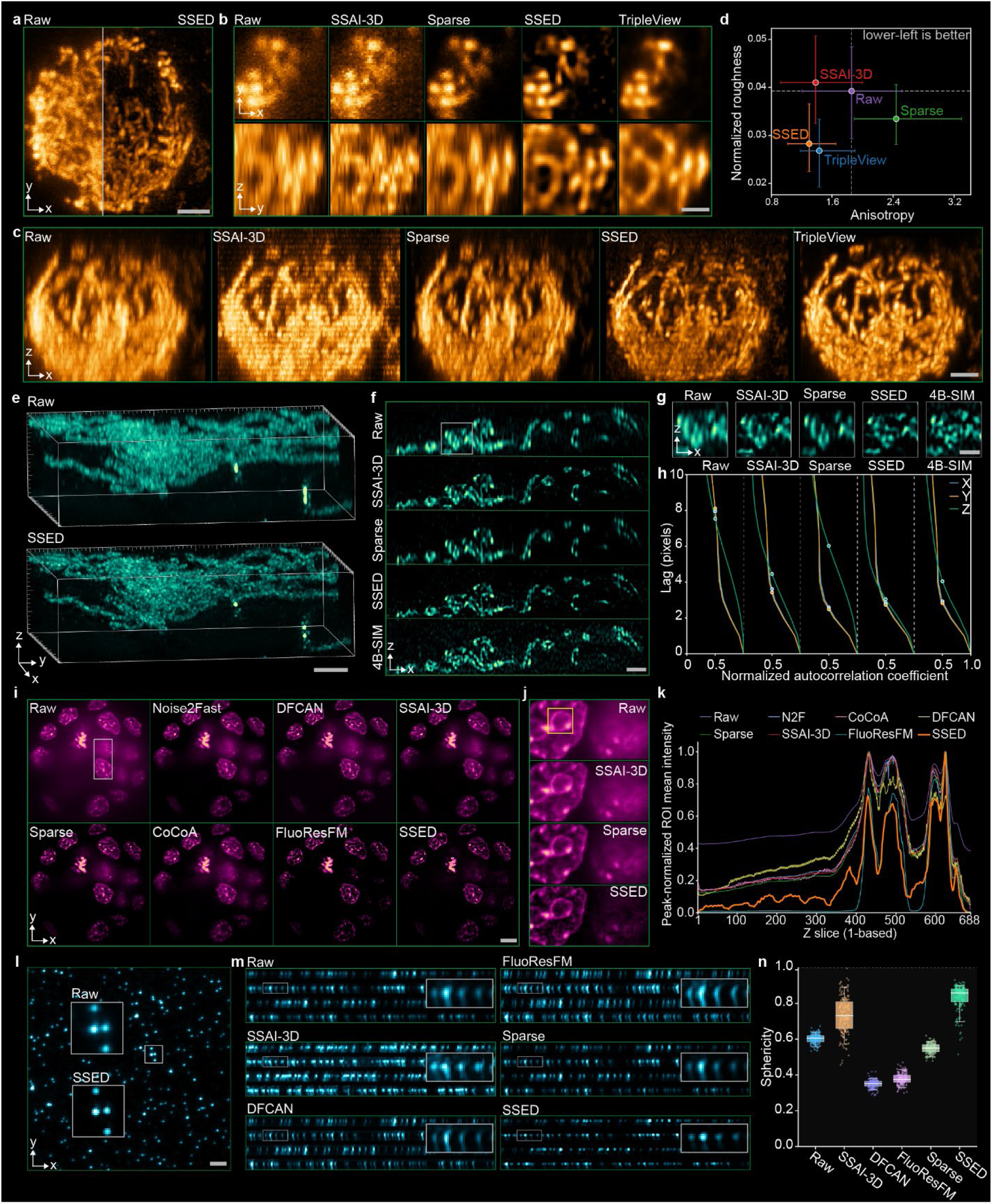
SSED achieves hardware-comparable 3D restoration with improved morphological fidelity, spatial isotropy and suppression of out-of-focus fluorescence. a–d, HCT-116 mitochondrial volumes acquired by single-view confocal microscopy, used to compare several restoration methods with TripleView. Representative Raw and SSED projections (a). b,c, Local xy and xz views (b) and xz MIPs (c) of Raw, SSAI-3D, Sparse, SSED and TripleView. Axial anisotropy plotted against signal-range-normalized fine-scale roughness, with the lower-left region indicating improved performance. The HCT-116 FWHM comparison used 100 independent candidate points (**d**). **e–h**, U2OS mitochondrial volumes acquired by conventional 3D-SIM, used to compare several restoration methods with 4B-SIM. Representative Raw and SSED volume renderings (**e**). Representative xz views of Raw, SSAI-3D, Sparse, SSED and 4B-SIM (**f**). Enlarged views of representative regions (**g**). One-dimensional autocorrelation curves along the X, Y and Z axes. The lag at which the autocorrelation coefficient reached 0.5 was used as the characteristic correlation scale (**h**). **i–k**, 3D fluorescence restoration in densely packed nuclei from a mouse blastocyst. Representative Raw and reconstructed sections obtained with Noise2Fast, DFCAN, SSAI-3D, Sparse, CoCoA, FluoResFM and SSED (**i**). Enlarged views of the boxed regions (**j**). Normalized axial intensity profiles across successive z planes within the indicated region (**k**). **l–n**, Restoration comparison of 100-nm fluorescent microspheres imaged by light-sheet microscopy, across several restoration algorithms. Representative Raw and SSED xy MIPs (**l**). MIP strips assembled from 99 consecutive sections in each of the xz and yz orientations across the indicated methods (**m**). Distributions of sphericity scores derived from 3D Gaussian fits (**n**). Scale bars, 2 μm (**a, c, e** and **l**), 1 μm (**b** and **f**), 0.5 μm (**g**), 10 μm (**i**).

In the raw stacks, the median axial-to-lateral FWHM ratio was 1.858, and median normalized fine-scale roughness (see Methods) was 0.0393 (Fig. 3d). SSAI-3D reduced the anisotropy ratio to 1.387 (25.3% below Raw), while roughness increased to 0.0410 (4.5% above Raw). Sparse reduced roughness to 0.0335 (14.7% below Raw), while the anisotropy ratio increased to 2.441 (31.4% above Raw), indicating a greater disparity between axial and lateral feature widths. SSED reduced both metrics relative to Raw. The median anisotropy ratio decreased to 1.303 (29.9% below Raw), and median roughness decreased to 0.0283 (27.9% below Raw). SSED and TripleView occupied a similar region of low anisotropy and low roughness in Fig. 3d. SSED had a median FWHM ratio closer to unity (1.303 versus 1.436 for TripleView), while TripleView had lower median roughness (0.0268 versus 0.0283 for SSED).

4B-SIM^25^ fills the axial frequency gap inherent to conventional 3D SIM by generating four-beam axial interference via precisely aligned mirrors in the optical path. We evaluated SSED and five baseline methods, including SSAI-3D and Sparse, on conventional 3D SIM volumes of U2OS mitochondria (immunolabeled with anti-TOMM20 primary and Alexa Fluor 488 secondary antibodies), using 4B-SIM images as a reference (Fig. 3e–h and Supplementary Fig. 6).

To assess how spatial correlations decayed along each axis, we computed one-dimensional autocorrelation functions (ACFs) independently along X, Y and Z (Fig. 3h). In all five volumes, the X and Y curves nearly overlapped over lags of 0–10 pixels (Pearson’s *r* = 0.9990 − 0.9993), with their 0.5 crossings differing by ≤0.19 pixels. The Z curves followed the same overall decay pattern, but their agreement with the lateral curves varied across methods. Sparse showed the largest departure, with the Z curve remaining above the lateral curves at short lags (*r*_*Z*−*X*_ = 0.84, *r*_*Z*−*Y*_ = 0.81). SSED showed the strongest correlation between the axial and lateral curves (*r*_*Z*−*X*_ = 0.98, *r*_*Z*−*Y*_ = 0.98). Its Z curve deviated only modestly from the lateral curves at short lags and decayed more rapidly at longer lags.

We used the lag at which the ACF reached 0.5 as the characteristic correlation scale (Supplementary Table 1). SSED showed the smallest spread across axes (2.74–3.04 pixels, range 0.31 pixels), whereas Sparse showed the largest (2.48–6.02 pixels, range 3.54 pixels). SSAI-3D yielded longer correlation scales than 4B-SIM along all three axes. The axial scale was shorter after SSED restoration than in the 4B-SIM reference (3.04 versus 4.05 pixels). These measurements show that SSED shortened spatial correlation scales and brought them into closer agreement across directions on the native sampling grid.

Adaptive optics (AO) is widely used in fluorescence microscopy to mitigate image degradation caused by optical aberrations. We next evaluated SSED on experimental aberration datasets acquired with a lattice light-sheet microscope equipped with AO for controlled aberration induction and correction. The paired acquisitions comprised aberration-induced and AO-corrected volumes. In phalloidin-stained PtK2 cells, induced aberrations obscured the fine actin mesh at the cell periphery, filamentous actin and stress fibers (Supplementary Fig. 7). Applying SSED to the aberrated volumes restored the visibility of these structures and improved image contrast and apparent resolution (Supplementary Fig. 7). Alongside the two preceding hardware-enhanced benchmarks, the AO experiment extended the reference set to controlled aberration-induced degradation. The resulting three datasets provided a common basis for assessing recovery of structures attenuated by degraded acquisition and for comparing SSED reconstructions with the corresponding hardware-enhanced volumes. Across these benchmarks, SSED recovered the principal 3D features and approached the corresponding hardware-enhanced results for selected structural or quantitative measures.

### Improved spatial fidelity of 3D fluorescence distributions

In fluorescence imaging, defocus causes emission from structures outside the focal plane to spread across multiple optical sections and contribute throughout the imaged 3D volume. A single optical section may therefore contain signals from structures at several depths. Optical aberrations further reshape this out-of-focus signal in a spatially varying manner, producing heterogeneous blur and making the spatial origin of the fluorescence difficult to recover. Recovering the 3D spatial distribution of fluorescence therefore requires an algorithm capable of assigning overlapping fluorescence contributions to their appropriate axial planes.

To this end, we first evaluated defocus suppression in a strongly defocused sample, benchmarking SSED against six representative restoration methods on a 3D stack of densely packed nuclei from a mouse blastocyst. In a representative raw section, fluorescence from nuclei above and below the focal plane overlapped with in-focus nuclear signal (Fig. 3i,j). These methods improved different aspects of image quality in line with their respective design objectives. For example, Noise2Fast reduced noise and produced a smoother image, whereas DFCAN sharpened nuclear features that were difficult to distinguish in the raw image. However, only FluoResFM and SSED visibly reduced the out-of-focus fluorescence. We quantified the axial intensity distribution across successive z planes within the boxed region shown in Fig. 3i. Both methods produced more tightly confined axial intensity profiles than the raw stack and the other reconstructions (Fig. 3k). Despite attenuating out-of-focus fluorescence, FluoResFM produced artifacts in axial views (Supplementary Fig. 8). These artifacts are attributable to independent 2D slice-based processing, which disrupts the spatial continuity of the fluorescent structures. SSED estimates the underlying 3D fluorescence distribution by fitting an optical forward model whose PSF is optimized jointly with the structure. This PSF describes how fluorescence from each specimen location contributes to the measured intensity across optical sections, constraining where signal is assigned in the reconstructed volume.

Beyond defocus, distortion induced by aberrations is a further major factor limiting faithful imaging. Wavefront aberrations can redistribute fluorescence across neighboring voxels and displace signal along the optical axis, thereby distorting the apparent shape of the underlying structure. Correcting these spatial distortions is therefore essential for restoring fluorescence to the positions corresponding to its source. We assessed this geometric fidelity using light-sheet images of 100-nm-diameter fluorescent microspheres^32^, whose isotropic shape provides a defined 3D reference (Fig. 3l). In the raw stack, the bead images were elongated along z and showed distortions that varied among beads, consistent with the pronounced anisotropy of the imaging system and uncorrected aberrations. To visualize these distortions, we computed four maximum-intensity projection strips, two in the xz plane and two in the yz plane, each spanning 99 consecutive sections (Fig. 3m). DFCAN, FluoResFM and Sparse sharpened the lateral bead profiles while leaving substantial axial blur, making the beads appear more elongated relative to their lateral widths. For all three methods, sphericity scores derived from 3D Gaussian fits fell below the raw value of 0.605 (Methods and Fig. 3n). SSAI-3D reduced axial elongation and increased sphericity to 0.732 (20.88% above the raw value), but pronounced artifacts persisted along the bead contours, indicating its vulnerability to substantial reconstruction artifacts in spatially complex images with pronounced aberrations. SSED, which optimizes the full volume with an axial isotropy loss, yielded the most nearly spherical fluorescence profiles and the highest sphericity score (0.859, 41.86% above the raw value). Together, the tighter axial confinement of nuclear fluorescence and the closer agreement of bead fluorescence with the expected spherical geometry support improved spatial fidelity of the 3D fluorescence distributions reconstructed by SSED.

The nuclear and microsphere results point to a limitation of slice-wise 2D processing. Fluorescence that propagates across depths and is distorted by spatially varying aberrations is difficult to recover when each optical section is treated in isolation. Accurate reconstruction therefore requires a physical imaging model to guide the redistribution of distorted fluorescence throughout the 3D volume, assigning each contribution to its appropriate source position. SSED uses the measured stack and physical imaging model to infer the source fluorescence distribution, substantially suppressing out-of-focus fluorescence while correcting the spatial distortions.

### Generalizability across imaging systems

The spatial distribution of fluorescence recorded in a 3D image stack can vary markedly with both the morphology of the labeled structures and the imaging systems^33^. We therefore evaluated SSED across five fluorescence microscopy modalities—two-photon microscopy, light-sheet microscopy, laser-scanning confocal microscopy, 3D SIM, and CS-fMOST—using SSAI-3D and Sparse as representative methods for comparison (Fig. 4a–e). Comparisons with additional restoration methods are provided in Supplementary Fig. 8. In two-photon images of mouse liver, SSED reduced the diffuse background and shortened the axial tails visible along cell boundaries in xz sections (Fig. 4a). To quantify feature widths, we selected 50 spatially separated intensity peaks independently in each stack and calculated the median FWHM from accepted Gaussian fits. In the liver volume, median axial FWHM fell from 8.38 voxels in the interpolated raw stack to 3.98 voxels after SSED, whereas median lateral FWHM remained largely unchanged (3.84 to 3.76 voxels). In light-sheet images of SU8686 pancreatic ductal adenocarcinoma spheroids, fine F-actin filaments and ring-like structures were more readily distinguishable after SSED, particularly in the enlarged xz view (Fig. 4b). The axial views also revealed differences between methods at the scale of individual membranes. In laser-scanning confocal images of U2OS cells, Sparse sharpened mitochondrial outer membrane contours in xy, but fluorescence remained spread along z. SSED reduced this axial spread, making membrane contours more distinct in yz sections (Fig. 4c). In 3D structured illumination images of vegetative Bacillus subtilis labeled with CellBrite Fix 488, SSED narrowed the membrane signal along z, delineating the rod-shaped cells in xz sections (Fig. 4d). In mouse cortex imaged by CS-fMOST, fine branches of axo-axonic cells were easier to follow against the background in xz projections (Fig. 4e).

**Fig. 4.**
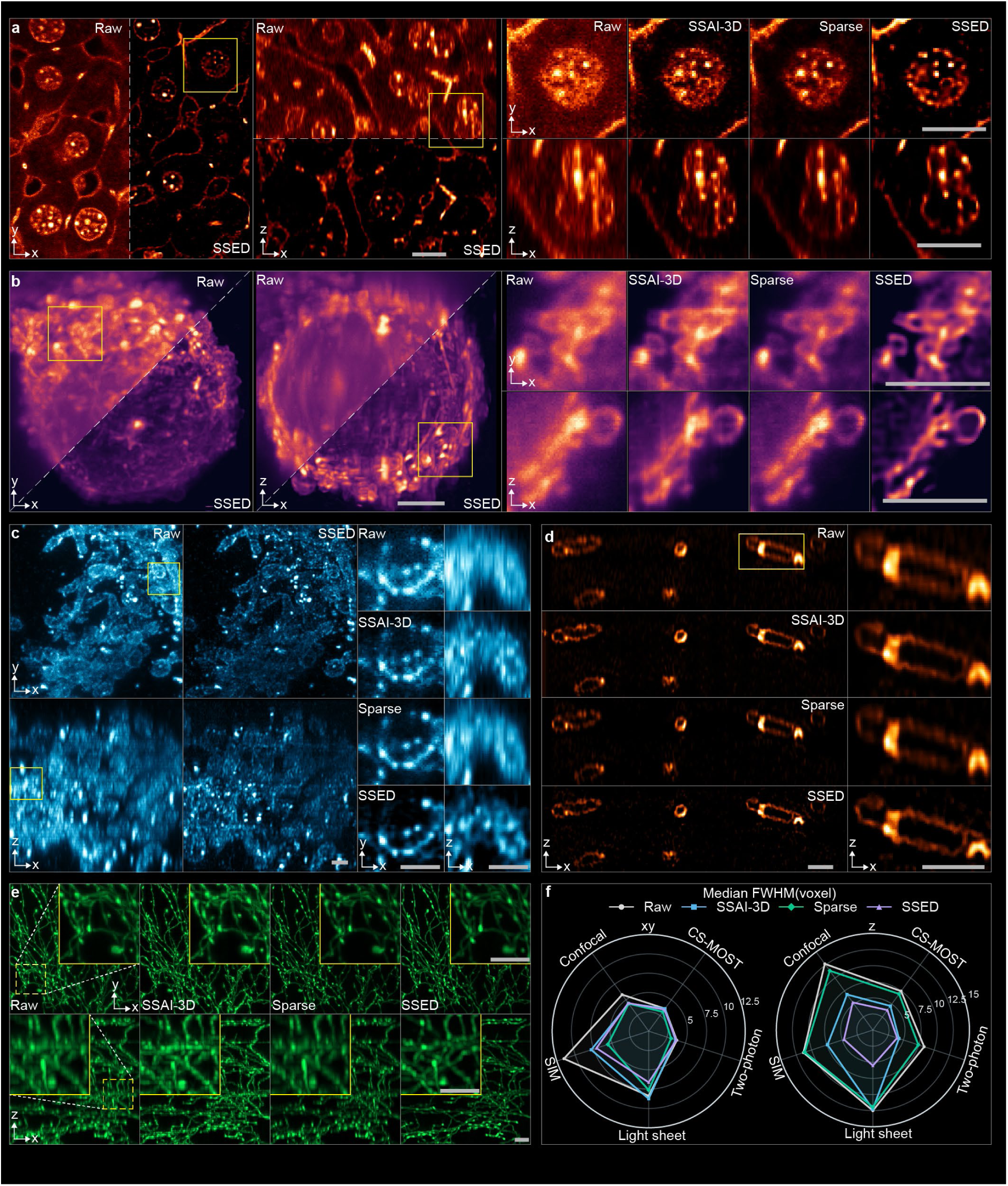
Cross-platform restoration across different fluorescence imaging modalities. **a–e**, Representative Raw, baseline and SSED views from two-photon imaging of mouse liver tissue (**a**), light-sheet fluorescence microscopy of SU8686 pancreatic-cancer spheroids (**b**), confocal imaging of the U2OS mitochondrial outer membrane (**c**), SIM of CellBrite Fix 488-labeled Bacillus subtilis (**d**) and CS-fMOST of mouse cortical axo-axonic-cell neurites (**e**); each dataset is shown in the projection directions and enlarged regions indicated in the panel. **f**, Radar plots of median lateral (XY) and axial (Z) FWHM for Raw, SSAI-3D, Sparse and SSED across the five datasets. For each dataset and method, 50 spatially separated, quality-controlled local intensity peaks were fitted independently; values are reported in voxels and smaller values indicate narrower fitted features. These peak-level measurements are within-volume analysis units rather than independent biological replicates. Scale bars, 10 μm (**a**), 5 μm (**b** and **e**), 0.5 μm (**c**), 1 μm (**d**).

Relative to the raw stacks, SSED reduced the median lateral FWHM across all five imaging systems by an average of 17.70%, corresponding to a mean improvement in lateral resolution of 25.03%. The improvements were more pronounced along the axial direction, with reductions in median axial FWHM ranging from 48.63% to 58.33% and a mean improvement in axial resolution of 122.17%. Consequently, resolution anisotropy decreased by an average of 44.02% (Fig. 4f and Supplementary Table 2). Representative lateral enhancement methods yielded axial FWHM values and resolution anisotropy close to those of the raw stacks, making the above estimates of axial resolution improvement broadly applicable to comparisons with these methods. Taken together, these results show that SSED consistently improved lateral and axial feature definition across specimens with distinct morphologies and across multiple fluorescence microscopy systems. This cross-sample and cross-modality performance is consistent with the self-supervised, input-adaptive learning strategy of SSED, which derives the restoration from each input stack and adapts to specimen- and modality-specific signal distributions.

### Improved consistency of mouse brain analyses

Neurobiological measurements depend on whether individual structures and their 3D geometry are faithfully represented. To test this, we applied SSED to two mouse-brain analysis workflows. The first used 3D nuclear segmentation in CUBIC-cleared, propidium iodide (PI)-stained mouse-brain volumes acquired by light-sheet microscopy in FF mode^34^ (Fig. 5a–e). The second used 3D dendritic-spine detection and principal-axis orientation morphometry in confocal stacks of Thy1-GFP M-line cortical neurons^11^ (Fig. 5f–j).

**Fig. 5.**
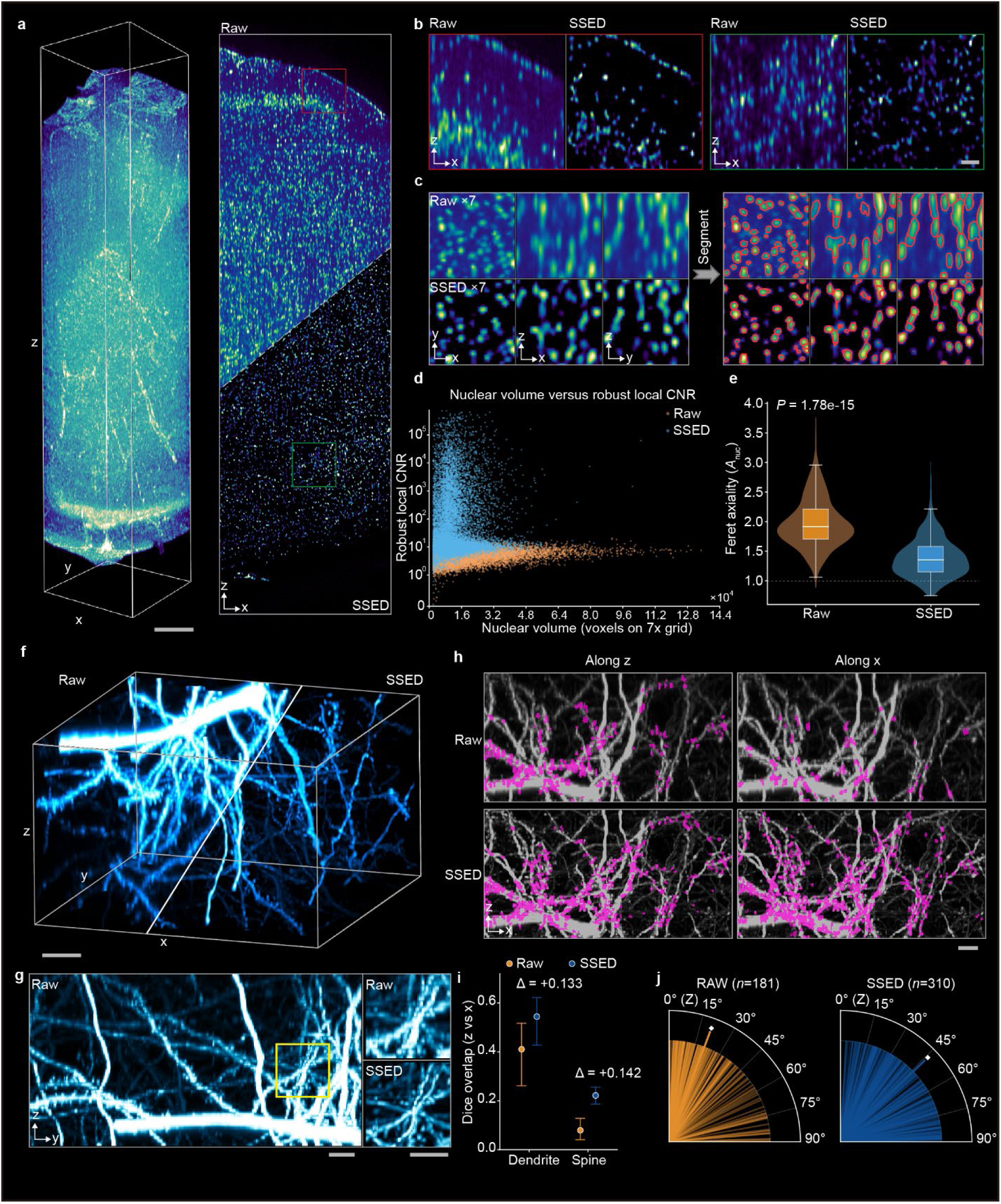
SSED improves nuclear and dendritic-spine segmentation consistency in the mouse brain. **a**, Volume rendering of propidium iodide-stained nuclei in CUBIC-cleared mouse brain acquired by light-sheet microscopy in FF mode (left), with a split xz view of the raw data (Raw) and the SSED reconstruction (right). **b**, Enlarged xz views of the two color-boxed regions in **a**, with Raw and SSED shown side by side for each region. **c**, Corresponding xy, xz and yz sections after sevenfold isotropic upsampling, with 3D Cellpose segmentation outlines overlaid at right. **d**, Robust local CNR versus segmented nuclear volume, expressed in voxels on the upsampled grid. Each point represents one nuclear candidate (Raw, *n* = 11,752 and SSED, *n* = 13,522 across 50 regions). **e**, Feret axiality of 500 matched nuclei (10 per region). The dashed line marks *A*_nuc_=1. Median axiality decreased from 1.916 in Raw to 1.353 after SSED. The paired comparison used the mean axiality in each of the 500 matched nuclei (two-sided Wilcoxon signed-rank test, *P* = 1.78 × 10⁻¹⁵). Within each violin, the center line and box indicate the median and interquartile range (IQR), respectively. Whiskers extend to the most extreme values within 1.5 × IQR of the box. **f**, Volume rendering images of Raw and SSED of Thy1-GFP M-line mouse cortical dendrites. **g**, Representative raw yz view and corresponding enlargements of the yellow-boxed region in Raw and SSED. **h**, xz MIPs showing DeepD3 spine detections (magenta) in the same volume analyzed along z (left) and x (right). DeepD3 detected 205 and 72 spine regions of interest (ROIs) in Raw and 360 and 385 after SSED along z and x, respectively. **i**, Dice overlap between the z- and x-oriented segmentations for dendrite masks (Raw, 0.410 and SSED, 0.544) and spine-ROI masks (Raw, 0.079 and SSED, 0.222). **j**, Polar-angle distributions of the 3D principal axes of segmented spines relative to the optical z axis. The median angle was 20.44° in Raw (*n* = 181 spines) and 46.00° after SSED (*n* =310 spines). The expected median for isotropically distributed, undirected 3D axes is 60°. Nuclear and spine measurements were obtained from one volume per dataset. Scale bars, 500 μm (**a**), 50 μm (**b**) and 10 μm (**f**–**h**).

In dense 3D nuclear volumes, scattering background and axial elongation frequently caused adjacent nuclei along the z axis to merge into under-segmented clusters in Raw images (Fig. 5b,c). Applying 3D Cellpose^35^ with identical hyperparameters to 50 spatial regions after 7× isotropic upsampling, SSED enabled the segmentation pipeline to separate nuclei merged along z. The number of segmented nuclear candidates increased by 15.1%, from 11,752 in Raw to 13,522 after SSED. The restored volumes also exhibited higher local contrast-to-noise ratios (CNRs) and a narrower distribution of nuclear volumes. To assess nuclear spatial isotropy independently of changes in object count, we analyzed 500 matched nuclei, with 10 matched nuclei per region across 50 regions, using the 3D Feret axiality index 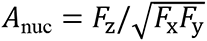. Here, *F*_x_, *F*_y_, *F*_z_ denote Feret diameters along the three orthogonal axes, and an index of 1 corresponds to a sphere. SSED reduced the median *A*_nuc_ from 1.916 in Raw to 1.353 (two-sided paired Wilcoxon signed-rank test, *P* = 1.78 × 10^−15^; Fig. 5e). These measurements show that SSED increased the number of nuclei detected while reducing the axial elongation of the segmented objects.

Reliable 3D morphometry of dendritic spines depends on resolving the narrow neck that separates each spine head from the dendritic shaft. In confocal volumes, submicrometer neck–head boundaries are blurred by axial PSF broadening and fluorescence spread across adjacent z planes. This blur can merge spines with the dendritic shaft or neighboring structures and elongate their apparent shapes along the optical axis. It can also produce different detection outcomes when the same volume is analyzed from orthogonal directions. We therefore asked whether SSED could improve spine detection while reducing orientation and view-dependent biases in downstream morphometry.

Using DeepD3^36^ with identical segmentation parameters for every reconstruction (Methods), we first compared orthogonal views of the Raw and restored volumes. SSED produced clearer neck–head boundaries and reduced axial overlap between neighboring spine signals in the xz and yz sections (Fig. 5f,g). In the z-oriented analysis, the number of automatically detected spine ROIs increased from 205 in Raw to 360 after SSED. SSAI-3D, Sparse and DFCAN yielded 204, 330 and 346 ROIs, respectively, whereas FluoResFM yielded 162. The lower count for FluoResFM was consistent with attenuation of weak fluorescence, which obscured faint spines and led to missed detections. Examples of spine ROIs detected after SSED that were absent from Raw are shown in Supplementary Fig. 9. The sensitivity of the common segmentation parameters is examined in Supplementary Note.

Axial PSF broadening can also bias estimates of spine orientation. To quantify this bias, we measured the polar angle between each segmented spine’s 3D principal axis and the optical z axis (Fig. 5j). For an isotropically distributed population of undirected 3D axes, the expected median polar angle is 60°. Among the ROIs retained for angle analysis, the median angle increased from 20.44° in Raw volumes (*n* = 181) to 46.00° after SSED (*n* = 310). The absolute deviation from the 60° isotropic benchmark decreased from 39.56° to 14.00°, corresponding to a 64.6% reduction in z-axis orientation bias.

We next examined whether downstream detection remained consistent when the same volumes were analyzed along the z and x directions. The xz MIP views of dendritic-spine detections obtained from analyses along the z and x directions are shown in Fig. 5h. SSED yielded 360 and 385 automatically detected spine ROIs in the z- and x-oriented analyses, respectively, compared with 205 and 72 in Raw. Among the tested methods, SSED showed the closest agreement between the two view-based counts (Supplementary Fig. 10 and Supplementary Table 3). SSED also produced the highest agreement between the two views, with Dice scores of 0.544 for dendritic masks and 0.222 for spine-ROI masks. The corresponding values for Raw were 0.410 and 0.079, respectively, representing a 181.0% increase in the spine-ROI Dice score after SSED restoration (Fig. 5i and Supplementary Table 3).

Together, these analyses show that SSED increased the completeness of spine detection, shifted measured orientations toward the isotropic 3D benchmark and improved agreement between orthogonal segmentations. SSED therefore provides a more consistent basis for quantitative 3D dendritic-spine morphometry.

## Discussion

Volumetric fluorescence microscopy inherently suffers from coupled 3D degradations—where diffraction, depth-dependent aberrations, axial anisotropy and photon noise jointly distort the recorded signal. Existing computational approaches largely fail to address this coupling: 2D slice-wise restoration methods do not explicitly account for cross-plane light redistribution, whereas supervised networks learn fixed mappings tied to predefined PSFs and specific training distributions, limiting their generalizability across unseen modalities and specimens. These limitations motivated us to develop SSED, a restoration framework that infers a sample-specific optical degradation from each input volume instead of learning a static image-to-image mapping. By embedding physical optical constraints into a self-supervised generative forward model, SSED jointly infers the latent specimen geometry and the sample-specific image formation process directly from a single corrupted stack. This physics-reasoned paradigm enables calibration-free restoration across diverse degradation regimes and microscope architectures, approaching the quantitative fidelity of complex multi-view and super-resolution instruments and provides a foundation for high-fidelity quantitative morphometry of large, structurally complex biological systems.

These results are important because biological structures are intrinsically 3D, whereas much image restoration remains organized around individual focal planes, falling short of the growing demands for studying complex biological systems such as organoids^37^ and neural circuits. In a 3D fluorescence volume, optical aberrations, axial optical-transfer-function anisotropy, diffraction and photon noise redistribute signal across neighboring z planes. The information needed to distinguish a genuine boundary, branch or nucleus from an out-of-focus tail is therefore often distributed across the volume rather than confined to a single image plane. Plane-wise restoration may improve apparent sharpness while leaving objects axially elongated, disrupting cross-plane continuity or introducing slice-to-slice artifacts^15,38^. By optimizing the volume in native 3D space, SSED can use cross-plane structural redundancy to constrain morphology, topology and orientation jointly. Volumetric restoration is thus not merely a higher-dimensional extension of planar enhancement; it is necessary for converting fluorescence stacks into more faithful representations of biological geometry.

As with any self-supervised inverse problem operating on a single measurement, the resolving power of SSED could be bounded by the information content of the raw acquisition^19,39,40^. Under regimes of extreme photon starvation or overwhelming background fluorescence, where high-frequency structural cues fall below the noise floor, the recorded volume provides limited physical constraints to uniquely decouple fine specimen features from the optical forward model. In such boundary conditions, because SSED is strictly governed by physical consistency rather than external generative priors, it conservatively refrains from hallucinating unmeasured details.

With the growing demand for volumetric imaging of 3D specimens, faithful restoration of the acquired volume has become a prerequisite for quantitative biomedical analysis. We treat the measured volume as the fundamental object of inference and recover underlying biological structure through physics-constrained, 3D analytical reconstruction. This 3D-native paradigm can jointly account for cross-plane signal redistribution, aberration, anisotropy and noise, converting volumetric measurements into more faithful representations of specimen geometry. By recovering biological organization directly in the native volume, this paradigm could provide a more reliable basis for visualizing and quantifying biological systems across scales, from tissue architecture to subcellular structures.

## Methods

### Datasets and imaging acquisition

We evaluated SSED on controlled simulations and on 3D fluorescence volumes acquired with complementary optical systems. The primary biological benchmark was a public spinning-disk confocal dataset of DRAQ5-labeled human induced pluripotent stem cells (hiPSCs), supplemented by an EGFP-labeled endoplasmic-reticulum volume for filamentous structures. Three experiments provided hardware references: single-view confocal stacks of HCT-116 mitochondria paired with a three-view confocal reconstruction, conventional SIM stacks of TOMM20/Alexa Fluor 488-labeled U2OS mitochondria paired with four-beam SIM, and uncorrected and hardware-adaptive-optics-corrected stacks of phalloidin-stained PtK2 cells. Three further datasets supported the structural analyses: a publicly available B16F10 mouse melanoma volume with Alexa Fluor 488– phalloidin-labeled actin imaged by line-scanning confocal microscopy, light-sheet images of 100-nm fluorescent microspheres, and a mouse-blastocyst volume of densely packed nuclei.

To test cross-platform generalization, we analyzed volumes acquired by two-photon microscopy (mouse liver), light-sheet fluorescence microscopy (SU8686 pancreatic-cancer spheroids), laser-scanning confocal microscopy (U2OS mitochondrial outer membranes), SIM (CellBrite Fix 488-labeled Bacillus subtilis) and chemical-section fluorescence micro-optical sectioning tomography (CS-fMOST; mouse cortical axo-axonic-cell neurites). Downstream analyses used a CUBIC-cleared, propidium-iodide-labeled mouse-brain volume acquired on a light-sheet system and a Thy1-GFP M-line mouse-brain section acquired by confocal microscopy for dendritic-spine analysis. Public datasets were used as distributed by their original providers.

Each volume was reconstructed independently. SSED is a self-supervised optimization: no external paired training set, measured calibration PSF or fluorescent-bead standard entered the reconstruction, and the model was optimized anew for every volume. For simulations, the uncorrupted volume served as the reference and was never used to optimize the model.

### Preprocessing and intensity normalization

#### Image reading and volume formation

Slices were read in natural filename order and assembled into a single-channel volume of Z × H × W voxels. Integer and floating-point images were both accepted; 8-bit stacks were divided by 255, whereas all other inputs were divided by their global maximum. A per-dataset crop was applied next, and the cropped volume was divided by its own maximum.

#### Wavelet background estimation and non-negativity

We adopted the background-preprocessing strategy of Sparse^18^. Because this strategy estimates only a low-frequency background, its slice-wise 2D application does not disrupt spatial continuity. A background volume was estimated for each z slice by 2D discrete wavelet decomposition (Daubechies-6 wavelet, seven levels, three iterations). Intensities above the slice mean were clipped to the mean before decomposition. At each iteration, only the low-frequency approximation coefficients were retained, the detail coefficients were set to zero, and the inverse transform returned the background estimate. For positive-threshold correction, the residual was limited to 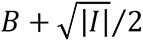 before the next decomposition. The background was then subtracted from the normalized image and the residual was passed through a ReLU, with a small offset 1 × 10^−6^ added to avoid exact zeros; this residual formed the reconstruction input.

#### Axial interpolation and boundary padding

When axial upsampling was required, the residual volume was resized along z only, by trilinear interpolation, so that the resampled grid approached isotropic spacing. The upsampling factor followed from the ratio of axial sampling interval to lateral pixel size:

*u* = Δ*z*⁄Δ*x* ; *u* ∈ {1, 4, 8, 12, … } for the reported isotropic-upsampling rule Before tiling, the volume was padded by replication on all six faces so that every dimension, including the upsampled z dimension, was divisible by eight, matching the three downsampling levels of the 3D encoder–decoder. A second replication padding of half the PSF kernel size preceded each valid convolution. Replication padding, rather than zero padding, avoided artificial dark borders at the volume faces.

#### Block-wise processing

Large volumes were reconstructed as overlapping sub-volumes. The default tile was 80 × 80 × 80 voxels with a nominal overlap of overlap_size = 16^3^, giving a 64-voxel stride at native resolution (axis_upsample = 1). Tile start positions were taken from the first valid position and from the final edge-aligned position, so that coverage remained complete when a dimension was not an integer multiple of the stride. Each tile was divided by its 99.9th-percentile intensity before optimization, and that percentile was restored during assembly. Tile outputs were blended with a separable linear taper from 0.1 to 1 across each overlap, taking the minimum of the three directional weights at corners; the final volume was the weighted sum divided by the accumulated weights, clipped to non-negative values, cropped to the unpadded dimensions and normalized by its maximum.

### Learnable two-component PSF

The forward model represents the unknown PSF as a parametric anisotropic Gaussian component and a sample-specific learnable residual. For a kernel voxel (z, y, x), the Gaussian base is

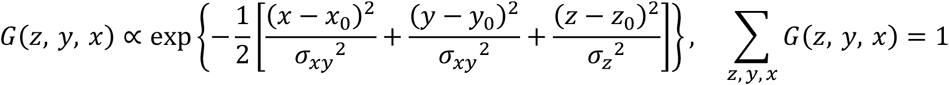

with its sum normalized to one. The residual is a learnable 17 × 17 × 17 tensor K, initialized to 0.5 at every voxel. Once released, the residual is trilinearly interpolated to the selected kernel size, clipped to [0, 1], mixed with the normalized Gaussian base and renormalized to unit sum, giving the effective PSF

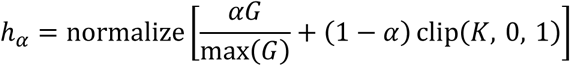

Equivalently, ℎ*_α_* = ℎ_base_ + Δℎ*_α_* , with ℎ_base_ = *αG*⁄max(*G*) and Δℎ*_α_* = (1 − *α*) clip(*K*, 0, 1) before renormalization. Note that this is an operational decomposition: the residual enters as a non-negative mixture and does not represent a separately measured calibration PSF.

The initial Gaussian widths were estimated from the input volume after background subtraction and optional z interpolation. Up to 500 of the strongest 3 × 3 × 3 local maxima were selected, and a 15-point profile through each maximum was fitted independently along z, y and x with a Gaussian plus constant-offset model. Fits with *σ* ≥ 10 voxels or failed fits were discarded, and the mean of the retained widths supplied the initial PSF parameters; when no valid fit remained, the analytic fallback *σ_xy_* = 1, *σ_z_* = 0.3 × axis_upsample was used. Gaussian width and the reported FWHM are related by FWHM = 2√(2 ln 2)*σ*.

The Gaussian widths were optimized as scalar parameters while the residual tensor, fusion field and learned background remained frozen. The widths were unfrozen at epoch 200 and were no longer updated after epoch 400, when the residual tensor, fusion field and background were released. The Gaussian-to-residual mixing coefficient was annealed linearly from 1.0 at epoch 400 to 0.8 + 0.2 clip(fusion_factor, 0, 1) by epoch 600. The effective PSF was renormalized after every forward pass, and the z width was constrained to at least 0.1 voxel after epoch 400. Each tile was optimized independently, and tile-level PSFs were retained for inspection.

A learnable background field was parameterized by a 20 × 20 × 20 tensor, initialized to the 10th percentile of the tile input, Gaussian-smoothed (*σ* = 2 voxels), trilinearly interpolated to the tile size and passed through a LeakyReLU(0.01) before being added to the blurred reconstruction.

### Loss functions and two-stage training

For each tile, a random tensor was drawn once and mapped by the 3D generator to the candidate structure, the effective PSF and the learned background, so that

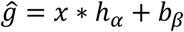

where ⊗ denotes 3D convolution with replication-padded boundaries. Optimization acted directly on the parameters of the generator, PSF and background, independently for every volume or tile. The data-fidelity loss combined a voxel-wise L1 term with a 3D structural-similarity term, weighted 0.3 and 0.7 in the stage objectives. The prediction was compared with the normalized observation at input resolution; when the volume had been axially upsampled, every u-th z plane of the prediction entered the observation-resolution term. 3D SSIM used an 11-voxel window. The two fidelity terms were 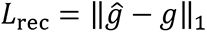 and 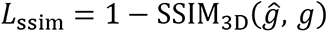.

The continuity term was an intensity-weighted second-order finite-difference penalty. The reference volume was smoothed with a 3 × 3 × 3 mean filter, and the weights sigmoid[(0.8 − *I*_smooth_)⁄0.02] gave stronger smoothing to dark background while preserving high-intensity edges. The anisotropic scale factor was *λ_t_* = axis_upsample. A squared-gradient 3D total-variation term was computed as well, but its weight was zero in the reported configuration. Structural initialization was anchored by an L1 consistency term *L*_init_ = ǁ*x* − *g*_interp_ǁ _1_ between the candidate structure and the interpolated observation.

#### Adaptive axial-isotropy loss

In the second stage, the adaptive axial-isotropy loss *L*_iso_ pulls reconstructed intensity along z toward a reference-derived local axial centroid. Every quantity derived from the reference and from the adaptive weighting field was detached from the gradient graph, so that only the reconstruction was optimized.

### Network architecture and implementation

The generator was a single-channel 3D encoder–decoder with three resolution levels of 16, 32 and 64 channels and a 128-channel bottleneck. The decoder upsamples bilinearly and returns a single volume. Convolutional and linear layers were initialized with Kaiming-normal weights, and batch-normalization layers, where present, with unit scale and zero bias. A LeakyReLU with negative slope 0.01 followed the generator output and the learned background field. Block order, normalization and skip connections follow the reference UNet3D implementation.

SSED was implemented in PyTorch 1.13.1 and run on a single NVIDIA RTX 4090 GPU under CUDA 11.7, with NumPy, OpenCV, tifffile, PyWavelets, SciPy and natsort for image I/O and preprocessing. Reconstruction is a per-volume test-time optimization: tiles were dispatched independently across the available GPU and blended as described above, and neither minibatch sampling nor parameter sharing across volumes was used.

### Simulated degradation models

#### Anisotropy and kernel support

Synthetic ground-truth volumes contained randomly distributed isotropic spheres and were convolved with normalized 3D Gaussian PSFs. The lateral width was held fixed while the axial width increased across conditions; the learnable PSF used a cubic support, and an expanded axial-support control tested whether residual axial broadening arose from truncation of the Gaussian tail rather than from the reconstruction itself. The volume, the number of spheres and the PSF widths were fixed across conditions:

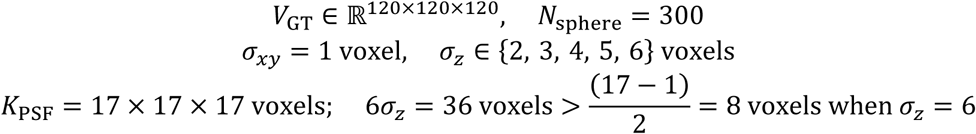

#### Wavefront aberration

Aberrated PSFs were generated for the Noll-normalized modes Z5–Z28 (24 modes; piston, tilt and defocus, Z1–Z4, excluded), each applied separately at four RMS wavefront amplitudes from 0.10λ to 0.40λ in steps of 0.10λ. The aberration phase was propagated through a scalar confocal model, with the confocal intensity PSF computed as |ℎ|^4^, cropped to 17 × 17 × 17 voxels and normalized to unit sum. The PSFs were convolved with a 64 × 64 × 64 volume.

The optical parameters were

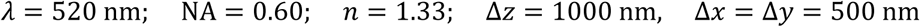

and the mode set, amplitudes and kernel support were

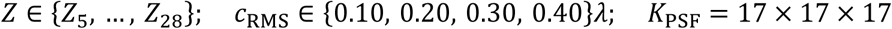

The pupil was evaluated on a 256 × 256 grid with 50-nm lateral sampling before binning to the output voxel spacing.

#### Poisson–Gaussian noise

For a blurred intensity I_blur_ scaled to a peak photon number *P*, the degraded image was

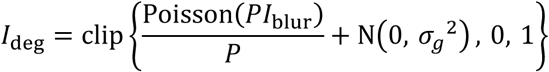

The normalized blurred volume was convolved with a Gaussian kernel of *σ_ZYX_* = (3, 1, 1) voxels using reflected boundaries and a 4*σ* truncation, without renormalizing the reference. Poisson noise was applied first, followed by zero-mean Gaussian read noise, and the result was clipped to [0, 1].

The four noise levels were defined as

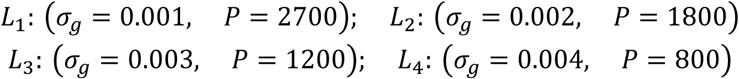

where L1 is the mildest condition and L4 the most severe; the source project numbered them in the opposite order.

#### Simulated tubular objects

The filamentous reference volume was taken from the simulated tubular objects dataset^11^. We used it as a structural reference and convolved it with Gaussian PSFs of (*σ_xy_*, *σ_z_*) = (1, 2), (1.5, 3) and (2, 4) voxels to generate controlled tubular degradations.

#### Coupled degradation

A pre-corrected Tg(kdrl:EGFP) zebrafish-embryo vascular volume served as the reference. The input was obtained by subtracting the global minimum (99) from the original ground-truth volume without further thresholding. Degradation used a unit-sum mixed-confocal PSF ( |ℎ|^4^ ) with 17×17×17 support at 0.15*λ* aberration severity, mixed Noll-mode coefficient ratios (*Z*_4_: *Z*_6_: *Z*_8_: *Z*_10_: *Z*_11_: *Z*_15_ = 0.1: 0.2: 0.2: 0.2: 0.2: 0.1) and voxel sampling (Δ*z* = 300 nm, Δ*x* = Δ*y* = 150 nm). The degraded volume was produced by 3D FFT convolution in same mode and clipped at zero. Poisson–Gaussian noise used a peak photon count of 1200, a read-noise standard deviation of 0.25 photon. Full and ablated models were evaluated on ten independent 80 × 80 × 80-voxel blocks.

### Quantitative metrics

#### FWHM Resolution and isotropy

Local resolution was measured on candidate peaks detected with a 3 × 3 × 3 maximum filter. Peaks lay at least 16 voxels from every volume boundary and at least 5 voxels apart in Euclidean distance, and the 100 brightest were retained, except in the cross-modality comparison, where the 50 brightest were used, without further intensity thresholding or tail exclusion. A 31-voxel profile (15-voxel half-window) through each peak was fitted with a Gaussian plus constant background; fits with non-finite parameters, *R*^2^ < 0.2 or any directional FWHM > 20 voxels were rejected, and accepted peaks entered the analysis without further filtering.

#### Similarity, signal-to-noise and residual noise

For simulations with a known reference, 3D SSIM was computed with the same 11-voxel window used in training, and PSNR as 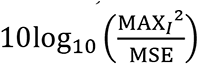 with a data range of 1 after normalization to [0, 1]. Residual noise was quantified with a Laplacian–MAD estimator on a 3D six-neighbor Laplacian kernel, with common support defined by the intersection of the non-zero regions of the raw and SSED volumes after one-voxel erosion and a minimum of 50 support voxels per slice. The analysis retained 60 z slices per noise level and paired raw and SSED by z index.

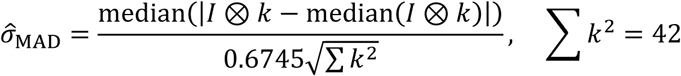

#### Fine-scale roughness and local SNR

To quantify local fine-scale intensity fluctuations while accounting for differences in signal amplitude, each volume was normalized with its 1st and 99.5th intensity percentiles and clipped to [0, 1]. For each selected point, an 11 × 11 × 11-voxel neighborhood was extracted and its central 7 × 7 × 7 region analyzed to reduce boundary effects. A Gaussian filter of 1-voxel standard deviation estimated the local intensity gradient; the 3D Sobel gradient magnitude was then computed, and voxels below the local median gradient were retained. Voxels in the lowest-intensity 20% of the region were excluded to reduce background contributions.

The residual high-frequency component was

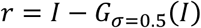

with a Gaussian smoothing standard deviation of 0.5 voxel, and its amplitude was estimated by a robust median absolute deviation:

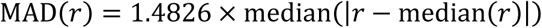

Signal-range-normalized fine-scale roughness was

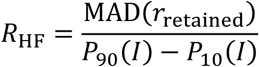

Lower roughness indicates weaker relative high-frequency fluctuations and a smoother local texture. As an auxiliary measure of local noise suppression, we computed

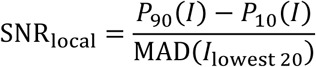

Higher local signal-to-noise values indicate a larger local signal range relative to the background fluctuation; this measure is reported separately from fine-scale roughness.

### Downstream analyses

#### Mouse-brain nuclear segmentation

CUBIC/PI mouse-brain volumes were analyzed as paired raw and SSED stacks. The source TIFFs had QYX axes, with Q treated as the physical z direction and an original size of 1,400 × 400 × 400 voxels. With a fixed seed (20260622), 1,000 candidate crops of 40 × 40 × 40 voxels were drawn in source space and scored as

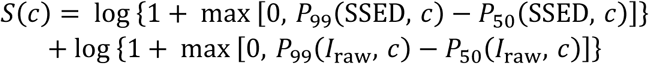

where the two terms score the 99th- and 50th-percentile intensities of the SSED and raw stacks independently. The scores were summed, the highest-scoring quarter was retained, and 50 crops were selected at random from that quarter, with the same source coordinates used for both stacks. Each crop was converted to float32, non-finite values were replaced by zero, and each stack was normalized independently to its *P*_1_ and *P*_99.8_ values, clipped to [0, 1] and interpolated three-dimensionally by a factor of seven to yield 280 × 280 × 280-voxel inputs. The observed P1–P99.8 ranges were [0, 0.2500269421] for SSED and [0, 0.3269230723] for raw.

Nuclei were segmented in 3D with the Cellpose cpsam_v2 model at a diameter of 30.0 voxels in the sevenfold-upsampled space, a minimum size of 12 voxels and anisotropy 1.0. Each crop yielded a crop-local label image, labels were not merged across crops, instances smaller than 2,000 voxels were removed and the surviving labels were re-indexed consecutively.

#### Dendritic-spine detection and orientation

Thy1-GFP M-line mouse-brain confocal stacks had shape 208 × 400 × 400 (Z × Y × X), with nominal sampling of 0.21 μm per pixel in x and y and 0.25 μm between z planes. Dendrites and spines were analyzed with the DeepD3 model after global robust normalization to *P*_1_ and *P*_99.8_ and linear mapping to [−1, 1]

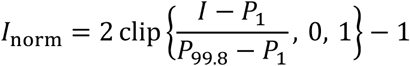

with reflection padding to dimensions divisible by 32. Dendrite masks used a probability threshold of 0.70, a minimum connected-component size of 100 voxels and 26-neighbor connectivity, followed by 11 iterations of 3D binary dilation. Spine probabilities were thresholded at 0.70, and spine ROIs were extracted as 3D connected components with 26-neighbor connectivity, retaining components of 20–1,000 voxels with an axial span of at least one plane.

## Data availability

The publicly available datasets used in this study are accessible through the repositories associated with the original publications. Additional data supporting the findings of this study will be made publicly available upon publication of the peer-reviewed article.

## Code availability

The source code for SSED will be made publicly available upon publication of the peer-reviewed article.

